# Preservation conditions of cow rumen fluid impact differently the diversity and taxonomic composition of the rumen bacteria when analyzed by rDNA or rRNA amplicon profiling

**DOI:** 10.64898/2026.12.07.771848

**Authors:** Lysiane Dunière, Philippe Ruiz, Frédérique Chaucheyras-Durand, Evelyne Forano

## Abstract

Effective preservation of rumen fluid for downstream analysis is required, particularly when large-scale or longitudinal studies are carried out that do not allow quick DNA (or RNA) extractions after sampling. Rumen samples are therefore generally frozen and archived for future use. However, the microbiota composition and diversity evolve with storage time, and preservation methods that maintain the integrity of bacterial profiles after freezing have yet to be identified. In the present work we tested the effect of storage time (1 to 12 months), and several factors such as temperature of storage and thawing, pelletization of samples or the presence of a nucleic acid protectant, on rumen bacterial composition and diversity assessed by DNA-based and RNA-based amplicon profiling. For both approaches, the bacterial profiles of fresh and preserved samples were broadly similar; however, storage time had a major effect on the alpha and beta-diversity of the microbiota analyzed through 16S-DNA amplicon sequencing (DNA-based). The Bray-Curtis distance between stored and fresh samples increased with storage time. Differential analyses using ALDEx2 identified several species as markers of fresh rumen samples, while numerous ASVs were depleted after one month of storage. These depleted ASVs were mostly affiliated with Gram-negative bacterial genera such as *Fibrobacter, Prevotella, Succinivibrio, Anaerovibrio, Treponema, Ruminobacter* and *Victivallaceae_species*. RNA-based amplicon profiling showed that pelletization and the use of the protectant greatly impacted the alpha diversity, and the model averaging approach indicated that the protectant alone could explain 96% of the model variation. ALDEx2 analysis revealed that 54 ASVs were depleted in samples containing the protectant compared with fresh samples, highlighting important changes in bacterial community structure. The animal donor effect was observed regardless of preservation time and method, both with DNA and RNA-based amplicon profiling. Nonetheless, DNA- and RNA-based approaches produced differences in the relative abundance several taxa in stored samples, such as Fibrobacterota or Ruminococcaceae. Our results suggest that storage of rumen fluid samples should not exceed one month if bacterial profiles are to maintain close to those of fresh samples, regardless of whether DNA- or RNA-based profiling is used. Moreover, although the protectant employed improved RNA integrity, it may significantly affect the alpha and beta diversity of the bacterial community analysed by cDNA amplicon sequencing.

## Introduction

The rumen ecosystem is central to nutritional research on ruminants, and large-scale studies are required to track how the rumen microbiota evolves in response to diet and other environmental factors such as agricultural practices or climate (Henderson et al., 2015; Huws et al., 2018; Palmonari et al., 2024; Souza et al., 2026). The composition and activity of the rumen microbiota are shaped by these parameters, and predicting how the community responds to environmental or dietary changes is essential for developing strategies that improve ruminant nutrition, increase feed-use efficiency, and limit environmental impacts. The rumen hosts a highly complex and dynamic community of microorganisms, composed of bacteria, archaea, protozoa and fungi, that degrade ingested plant material and produce volatile fatty acids and microbial proteins, which constitute the main energy and protein sources for the animal (Mizrahi et al., 2021). Microbiota profiling is now routinely used to characterize the rich and diverse microbial landscape in ruminants and to assess its variation in relation to environmental factors or diet. In most studies, bacterial taxonomic composition and diversity are examined with DNA-based 16S amplicon sequencing, because bacteria represent the most abundant and diverse microbial kingdom within the rumen. Preservation of rumen samples is indispensable for large-scale or longitudinal projects in which immediate DNA (or RNA) extractions after sampling is not feasible. Samples must therefore be transported to the laboratory and stored for a period of time before analysis. The most common preservation methods include freezing at -20°C or -80°C, lyophilization, and pellet storage. Several reports have shown that both the abundance of bacterial taxa at various phylogenetic levels and the total DNA yield are affected by the preservation method and duration, with storage time often reducing DNA recovery (Budel et al., 2022; Granja-Salcedo et al., 2017; Liu et al., 2025; Ma et al., 2022; Martinez-Fernandez et al., 2019). Consequently, bacterial diversity and richness are frequently lower in preserved samples than in fresh ones. Pelletization of rumen material before -80°C freezing was reported to increase DNA yield in one study (Granja-Salcedo et al., 2017). To improve preservation of the ruminal microbiota, DNA stabilizers such as commercial kits and other preservatives have been evaluated. The DNA/RNA Shield reagent (Zymo research) has proven reliable for stool collection, preservation, and storage (Kazantseva et al., 2021) and has been recommended for metatranscriptomic studies (Maghini et al., 2024). To our knowledge, its effects on the freezing step of rumen-sample preservation has not yet been examined. Moreover, several studies have reported that DNA-based (total bacteria) and RNA-based (potentially active bacteria) approaches yield different relative abundances of Gram-positive and Gram-negative populations depending on preservation method employed (Johnson et al., 2025). Thus, it is also important to determine how preservation influences microbial communities in relation to the nucleic acid fraction (DNA vs RNA) targeted for analysis. Therefore, the objectives of this study were to 1) determine the effects of different freezing temperatures and storage durations on the taxonomic structure of the rumen bacterial community, 2) test whether pelletization of rumen samples before freezing improves preservation of nucleic acids used for bacterial diversity analyses, 3) assess the added-value of the DNA/RNA shield protectant, and 4) compare the impact of these factors on the preservation of DNA and RNA extracted from rumen samples. By characterizing microbiota shifts relative to fresh rumen fluid, we aim to identify best practices for preserving microbial diversity and function in archived rumen samples.

## Methods

### Animals and rumen sampling

The animals were reared and sampled at the animal facilities of the INRAE Experimental Unit “Herbipôle”, UE1414, in Saint-Genès Champanelle, France. Procedures involving animals were carried out in accordance with the guidelines for animal research of the French Ministry of Agriculture and all other applicable national and European guidelines and regulations for experimentation with animals. The protocol was approved by the Regional Ethics Committee on Animal Experimentation (CREEA) and authorized by the French ministry with reference number APAFiS # #3277–2015121411432527 v5. Three rumen-fistulated multiparous non-lactating Holstein cows (mean body weight, 893 ± 22 kg kg) were used in the study for rumen sampling. The cows received a standard mixed diet with 3 kg /day of commercial concentrate and meadow hay *ad libitum*. The concentrate contained (% dry matter) 32% starch, 21% NDF, 11% ADF, 6% ADL and 16% crude proteins, as well as vitamin-mineral premix. The animals were fed the diet at least two weeks prior to the sampling day.

The rumen content was collected just before the morning feeding through the rumen cannula and transported to the laboratory within 15 minutes. The samples (approximately 1 L) were then filtered through a cheesecloth (500 µm pore size) and divided into sub-samples for DNA and RNA extraction.

### Sample preservation conditions

Rumen fluid (RF) samples intended for DNA extraction (96 samples of 1 ml from each cow, i.e 288 samples in total) were divided into two series as described in Figure 1. For samples preparation, half of the samples (1 ml volume for each sample) was centrifuged (12 000 rpm for 7 min) and the other half was not. Then, pellets and raw RF samples were divided into 2 parts, one of them being added (1:1 Volume) with DNA/RNA Shield (1 ml) as a protectant solution (Zymo Research, California, USA) and the other not. These samples were then divided into 3 series, subsequently stored at -20°C or -80°C, or snap frozen into liquid nitrogen (_liq_N_2_) before storage at -80°C. The samples were kept at -20°C or -80°C for 1, 3, 6 or 12 months. After storage time has expired, the samples were defrosted according to 2 procedures, either by being placed at 4°C for 1 hour, or by quick thawing for 5 min at 39°C.

**Figure 1.**
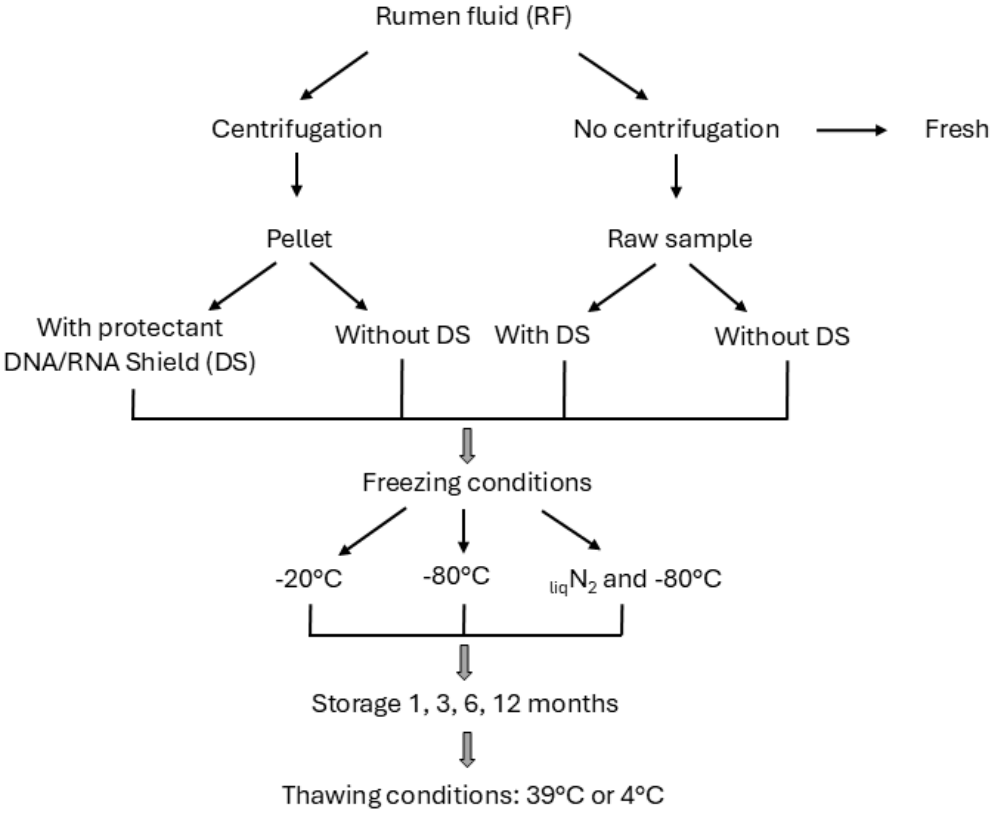
Conditions tested for the preservation of rumen fluid.

Fresh RF samples taken from the three cows were also immediately centrifuged (12 000 rpm for 7 min) and treated for DNA and RNA extractions, without storage (t=0).

RF samples intended for RNA extraction were treated exactly as the samples intended for DNA extraction, except that they were not stored at -20°C and were only defrosted at 4°C.

### DNA and RNA extraction and cDNA synthesis

After thawing, crude RF tubes and DNA Shield-treated RF tubes were centrifuged (12 000 rpm for 7 min) before DNA and ARN extractions. Nucleic acids were then extracted from the pellets of all the tested conditions described in Figure 1.

DNA was extracted via the DNeasy PowerSoil Pro Kit (Qiagen, Courtaboeuf, France) according to the manufacturer’s recommendations. DNA yield and quality were determined after Nanodrop ND One spectrophotometer (Nanodrop Technologies, France) and Qubit^®^ 2.0 (Thermo Scientific, USA) fluorometer. The DNA extracts were stored at -20 °C until analysis.

After thawing, total RNA was extracted as previously described (Segura et al., 2018). Briefly, the pellet was resuspended in TE buffer (10 mM Tris-HCl, 1 mM EDTA, pH 8) in 2 mL tubes containing 600 mg of 0.1 mm diameter zirconia/silica beads (Biospec, USA), 1 volume of AquaPhenol™ (pH 4.5) (Roth, France), 1/10 volume of 10% sodium dodecyl sulfate, and 3.5 μL of β-mercaptoethanol (PROLABO, France). The lysis of bacterial cells was performed using a FastPrep^®^-24 instrument (MP Biomedicals, France), twice for 30 seconds at a speed of 6 m/s. Total RNA was then purified from the bacterial pellet via the Nucleospin^®^ RNA (Macherey Nagel, Germany) according to the manufacturer’s recommendations. The RNA concentration was measured via both a Nanodrop ND One spectrophotometer (Nanodrop Technologies, France), and the RNA quality was analysed using an Agilent 2100 Bioanalyzer (Agilent Technologies, France).

One microgram of each RNA sample was reverse transcribed in triplicate using the SuperScript II Reverse Transcriptase kit (Invitrogen, Thermo Fisher scientific, France) with 300ng of random primer (Invitrogen) and 200 units of SuperScript II Rnase H.

### Metataxonomic analysis

Microbiota diversity and taxonomic composition were analysed via 16S rRNA gene amplicon sequencing for both DNA and cDNA samples. DNA and cDNA concentration and purity were assessed using a NanoDrop 1000 spectrophotometer (Thermo Scientific) by measuring the 260/280 and 260/230 absorbance ratios. DNA/cDNA was quantified with a Qubit spectrophotometer to adjust concentrations to at least 20 ng/µL, and a volume of 20 µL per sample was sent to the Roy J. Carver Biotechnology Centre (University of Illinois, Urbana-Champaign, USA) for PCR amplification, library preparation, and sequencing. The high-throughput sequencing was carried out with the Illumina NovaSeq SP 250nt pair-end read lane (Illumina, San Diego, CA). The used primer set targeted the bacterial V4 rDNA region and the sequences were 515F-5’-GTGYCAGCMGCCGCGGTAA for the forward primer and 806R-5’-GGACTACNVGGGTWTCTAAT for the reverse primer. Sequencing generated an average of 495,961 reads per sample.

Bacterial taxonomic assignment was performed via the rANOMALY (Theil and Rifa, 2021) pipeline based on the DADA2 package and was performed in R 4.3.2 (R Core Team (2021). R: A language and environment for statistical computing. R Foundation for Statistical Computing, Vienna, Austria. URL https://www.R-project.org/) for the pipeline’s steps of filtering, trimming, and dereplication to infer the sample composition and to remove chimeras. Multiple-sequence alignment was performed via the DECIPHER R package (Wright, 2016). The Silva nr v.138 database was used to assign taxonomies from kingdom to species.

All the diversity analyses were performed with the rANOMALY (Theil and Rifa, 2021) pipeline based on the Phyloseq R package (McMurdie and Holmes, 2013). Rarefied ASV abundances were used for the alpha diversity analyses. Beta diversity analyses were performed via a transformed abundance table with DESeq2’s variance stabilizing transformation (Love et al., 2014). The overall dissimilarity of the microbial community between groups and periods was evaluated via principal coordinate analysis (PCoA) on the basis of Bray-Curtis dissimilarity. The significance of differences between experimental groups was tested by analysis of similarity (ANOVA), considering Animal as repeated value. The Bray-Curtis distances between fresh and preserved rumen samples were extracted from Bray-Curtis dissimilarity matrix and candidate models explaining the Bray-Curtis distance values were built including the fixed factors (Pelletization, DNA/RNA Shield protectant, Freezing temperature and Thawing temperature) tested individually, in all possible combination (2-, 3- and 4-factor models) and with their corresponding interaction terms. Model averaging was conducted using the MuMIn package in R (2022, v1.48.11) (Burnham and Anderson, 2004). Candidate models were ranked using Corrected Akaike information criterion (AICc) (Gutierrez and Heming, 2018) and the effect of each tested factor was identified. Differential analysis between fresh and preserved rumen samples were then performed for the main factors identified through this information-theoric approach employing ALDEx2 (ANOVA-Like Differential Expression tool for high throughput sequencing data) paired comparison methods (Fernandes et al., 2014).

The sequence datasets generated during the current study are available in the SRA repository, (https://www.ncbi.nlm.nih.gov/sra/) as PRJNA1543380.

## Results

### Preservation conditions impact bacterial composition and diversity analysed by 16S rDNA amplicon profiling, while maintaining animal-specific microbial profiles

Fresh rumen fluids collected from the three donor cows showed broadly similar dominant bacterial profiles at the phylum level, with Bacillota and Bacteroidota representing approximately 70–75% of total reads in all three animals. Other phyla such as Actinobacteriota, Verrucomicrobiota, Pseudomonadota, Fibrobacterota and Spirochaeota were detected at lower relative abundances (Supplementary Figure S1). At this taxonomic level, fresh and preserved samples displayed very similar composition. At the family level , Lachnospiraceae were the most abundant, followed by F082-related taxa, Prevotellaceae, Christensenellaceae, Rikenellaceae, Atopobiaceae, Oscillospiraceae and Clostridia_family (Figure 2A). The bacterial profiles of fresh and preserved samples therefore appeared quite close. Beta-diversity analysis revealed a significant animal effect, indicating that cow-dependent bacterial profiles were maintained irrespective of the rumen fluid preservation strategy (Figure 2B).

**Figure 2.**
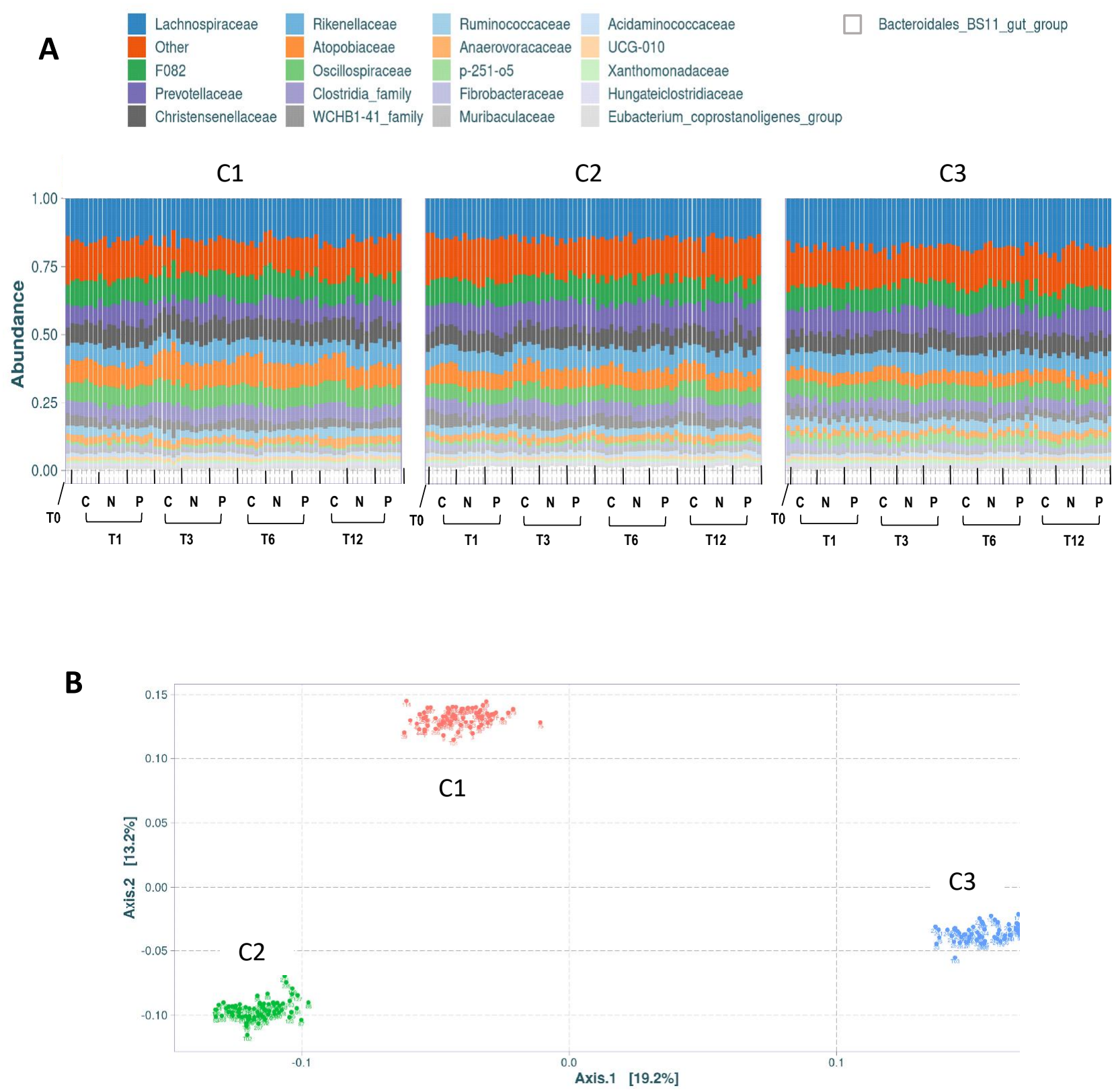
Bacterial families of the DNA samples from rumen fluid stored under various conditions (A) and Beta diversity analysis of the different samples via the Bray-Curtis distance (PCoA) (B). A, composition of the bacterial families is given for the 3 cows separately. T0: Fresh samples; T1, T3, T6, T12: samples after one, three, six or twelve-months conservation. C: samples preserved with DNA/RNA Shield protectant (DS); N: samples without DS protectant; P: pellets. For each of these conditions, the six samples are presented according to the following order: samples frozen at -20°C and thawed at 39°C, samples frozen at -20°C and thawed at 4°C, samples frozen at -80°C and thawed at 39°C, samples frozen at -80°C and thawed at 4°C, samples frozen in _liq_N_2_ and thawed at 39°C, samples frozen in _liq_N_2_ and thawed at 4°C. B, samples from each cow (C) are represented by the same color: C1,red: C2, green; C3, blue.

Alpha diversity was evaluated with the Observed ASVs, Chao1, Shannon and InvSimpson indices (Table 1), considering each preservation parameter. A significant effect of storage time was observed for all alpha diversity metrics (Table 1), reflecting a strong decrease in bacterial richness and evenness after three months of storage, compared with fresh samples (supplementary Figure S2). One month of storage did not cause a statistically significant reduction, but an increase in the indices was evident after twelve months (Supplementary Figure S2). This apparent increase may stem from DNA degradation over time, which can generate a biased rise in observed diversity. Thawing temperature (4°C versus 39°C) reduced the Inverse Simpson index (P=0.039) and tended to lower the Observed ASVs and Chao1 values relative to fresh sample (0.05<P<0.10). No difference was detected between the two thawing temperatures in pairwise ANOVA.

**Table 1.** *p* values from ANOVA of alpha diversity metrics according to condition vs fresh samples.

| **Index** | **Time** | **Pellet** | **Storage Temp** | **Protec** | **Thawing Temp** |
|---|---|---|---|---|---|
| Observed ASV | <2 x 10<sup>-16</sup> | 0.879 | 0.587 | 0.150 | 0.058 |
| Chao1 | <2 x 10<sup>-16</sup> | 0.895 | 0.582 | 0.160 | 0.055 |
| Shannon | <2 x 10<sup>-16</sup> | 0.801 | 0.461 | 0.135 | 0.115 |
| Inv Simpson | 6.24 x 10<sup>-12</sup> | 0.399 | 0.828 | 0.140 | 0.039 |

Pellet, pelletization, Temp, temperature ; Protec, protectant

To elucidate the impact of storage conditions on bacterial communities, we examined Bray-Curtis distances between fresh and preserved samples. Candidate models explaining the Bray-Curtis distance values were build considering each fixed factors alone, in combination and their interactions. Candidate models were ranked using Corrected Akaike information criterion (AICc), and model averaging was conducted using the Multi-Model Inference (MuMIn) package in R. The model containing only Time as a fixed factor explained the largest portion of community variations (20% of the model variance, Supplementary Table S1). Bray-Curtis distances increased progressively with storage time (Figure 3, Supplementary Figure S3). Thawing, Pelletization and the DNA/RNA Shield (DS) protectant accounted for 0.6%, 0.3% and 0.3% of model variation, respectively (Suppleme*ntar*y Table S1).

**Figure 3.**
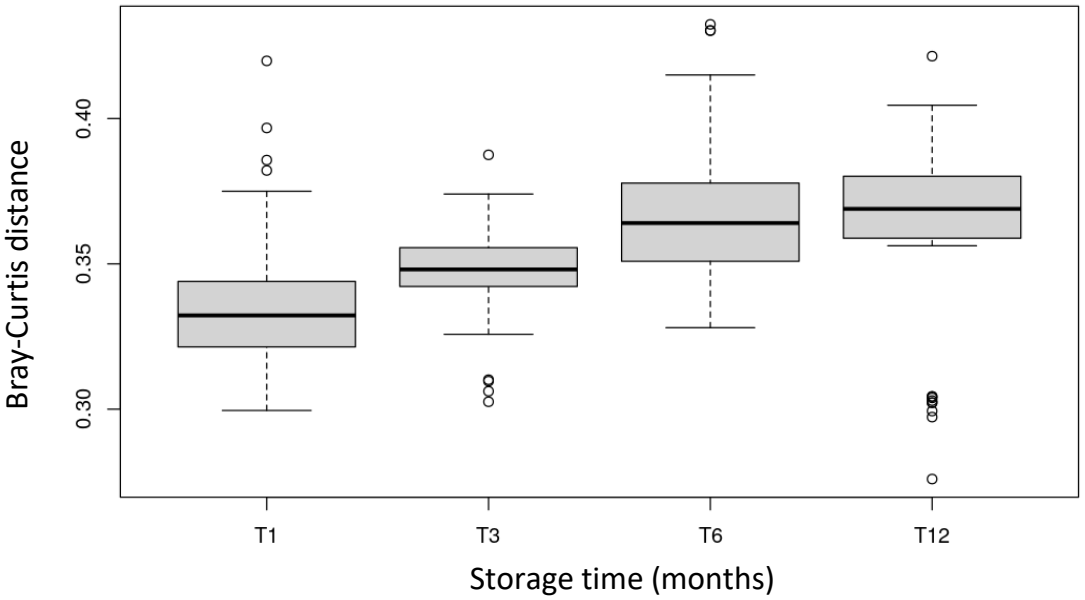
The Bray-Curtis distance to fresh samples increases with sample storage time. T indicates storage time in months; Y is the Bray-Curtis distance to fresh samples.

Differential analysis with ALDEx2 highlighted taxa that were depleted (or enriched) at specific storage times (Supplementary Table S2). Only one ASV (Firmicutes_A_species) was found significantly depleted in the fresh (T0) samples relative to all other time points (T1-T12). Additional ASVs (F082_species, Atopobiaceae_species, *Mogibacterium*_species, *Stenotrophomonas*_species, UBA915_species, *Syntrophococcus*_species) were repeatedly identified as depleted in T0 samples, albeit with lower consistency. These ASVs appear particularly resistant to storage stress, yielding higher DNA extraction efficiency after preservation and consequently higher relative abundance in stored samples compared with fresh ones. Concersely, for the stored time points, ALDEx2 identified specific depletion of ASVs relative to fresh samples: 34 ASVs for T1, 51 for T3, 47 for T6, and 43 for T12. A large proportion of these depleted ASVs belonged to Gram-negative genera (*Fibrobacter, Prevotella, Succinivibrio, Anaerovibrio, Treponema, Ruminobacter, Victivallaceae_species*). However, the ef-aldex values mostly fell within the range |1.0-2.0|, indicating overall moderate effects of the tested factors on the community structure.

### Preservation conditions also impact active bacterial community, analysed by 16S cDNA amplicon profiling, while maintaining animal specific bacterial profiles

We investigated preservation methods that could be applied to rumen fluid with the goal of optimizing bacterial RNA preservation for downstream assessments of active community members (e.g., metatranscriptomics). Total RNA was extracted, reverse-transcribed into complementary DNA (cDNA) and sequenced using the same technology and bioinformatic pipeline as for DNA samples. The preservation modalities examined were: addition of the DNA/RNA Shield (DS) protectant, storage of the microbial pellet versus the raw sample, different storage durations, and storage at -80°C with or without preceding snap-freeze in liquid nitrogen.

At the phylum level, irrespective of the storage modality, the composition of the active bacterial community of stored samples was very similar to that of fresh samples and to the profiles obtained by 16S DNA sequencing. The dominant phyla were Bacillota and Bacteroidota (∼70% of reads), followed by Actinobacteriota, Verrucomicrobiota and Fibrobacterota (Supplementary Figure S4). At the family level (Figure 4A), the most abundant active members across all samples were Lachospiraceae, followed by Prevotellaceae, Oscillospiraceae, Christensenellaceae, Ruminococcaceae, F082_related family, Atopobiaceae, and a Clostridia_family. The presence of the DS protectant consistently reduced the relative abundance of Prevotellaceae and Bacteroidales (by 40-60%), and increased the abundance of Oscillospiraceae and Ruminococcaceae approximately 1.5 fold, regardless of storage temperature and duration (Figure 4A, supplementary Table S3).

**Figure 4.**
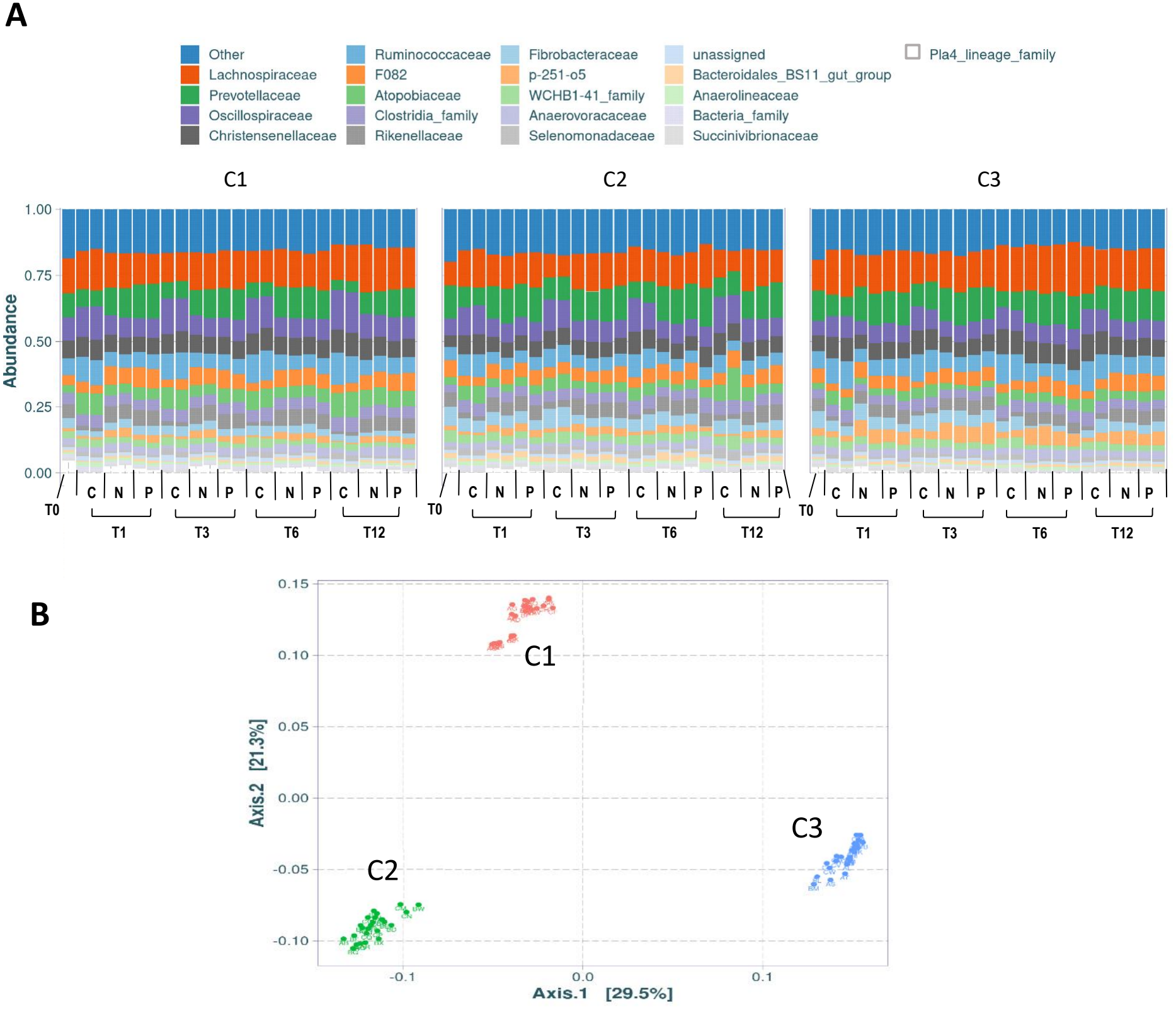
Bacterial families of the cDNA samples from rumen fluid stored under various conditions (A) and Beta diversity analysis of the different cDNA samples via the Bray-Curtis distance (PCoA). A, composition of the active bacterial families are given for the 3 cows separately B, samples from each cow are represented by the same color: C1, red: C2, green; C3, blue.

When comparing DNA and cDNA sequencing data, the relative abundance of Fibrobacterota was 2.7 times higher in preserved samples for cDNA (mean value 3.76 ± 1.59 %) than for DNA (mean 1.38 ± 0.81 %). Similarly, the Ruminococcaceae family abundance was twice higher in preserved samples for cDNA sequencing data (6.68 ± 2.25 % mean value), than for DNA sequencing data (3.15 ± 0.63%, mean value).

As for DNA analysis, cDNA beta-diversity analysis revealed a significant animal effect (p<0.001), indicating that cow-dependent active bacterial profiles were retained across all preservation strategies (Figure 4B).

Preservation methods influenced alpha diversity: observed ASV numbers and Chao 1 indices increased significantly with storage time, albeit with high variability (Table 2 and Supplemenary Figure S5).

**Table 2.** *p* values from ANOVA of alpha diversity metrics of cDNA samples according to condition vs fresh samples.

| **Index** | **Time** | **Pellet** | **Freezing Cond** | **Protec** |
|---|---|---|---|---|
| Observed ASV | 2.94 x 10<sup>-9</sup> | 0.006 | 0.819 | 3.43 x 10<sup>-7</sup> |
| Chao1 | 2.50 x 10<sup>-9</sup> | 0.006 | 0.807 | 4.08 x 10<sup>-7</sup> |
| Shannon | 0.850 | 1.26 x 10<sup>-5</sup> | 0.845 | 1.92 x 10<sup>-7</sup> |
| Inv Simpson | 0.541 | 0.049 | 0.696 | 0.508 |

Pellet, pelletization; Cond, condition; Protec, protectant

Focusing on specific RNA-preservation strategies, freezing conditions did not affect alpha diversity indices, whereas pelletization and the use of the DS protectant had a signficant impact on all indices (Table 2 and Supplementary Figure S5). Time also significantly affected Observed ASVs and Chao1. All treatments introduced greater variability between samples (Supplementary Figure S5), and none markedly improved preservation relative to fresh samples. Notably, alpha diversity metrics from DS-trated samples were significantly lower than those from non protected samples, suggesting that, without the DS protectant, RNA degradation artificially inflates diversity estimates.

The model averaging approach identified the factor combinations that most strongly affected the active bacterial structure, as reflected by Bray-Curtis distances between fresh and preserved samples. The model that included only the DS protectant explained virtually all of the variation (96%, Supplementary Table S4). Models incorporating sample preparation as a fixed factor or its interaction with the protectant each added only 2% explanatory power. Consequently, the most parcimonious model (without interaction) retained the DS protectant as the dominant driver of community structure (Figure 5A).

**Figure 5.**
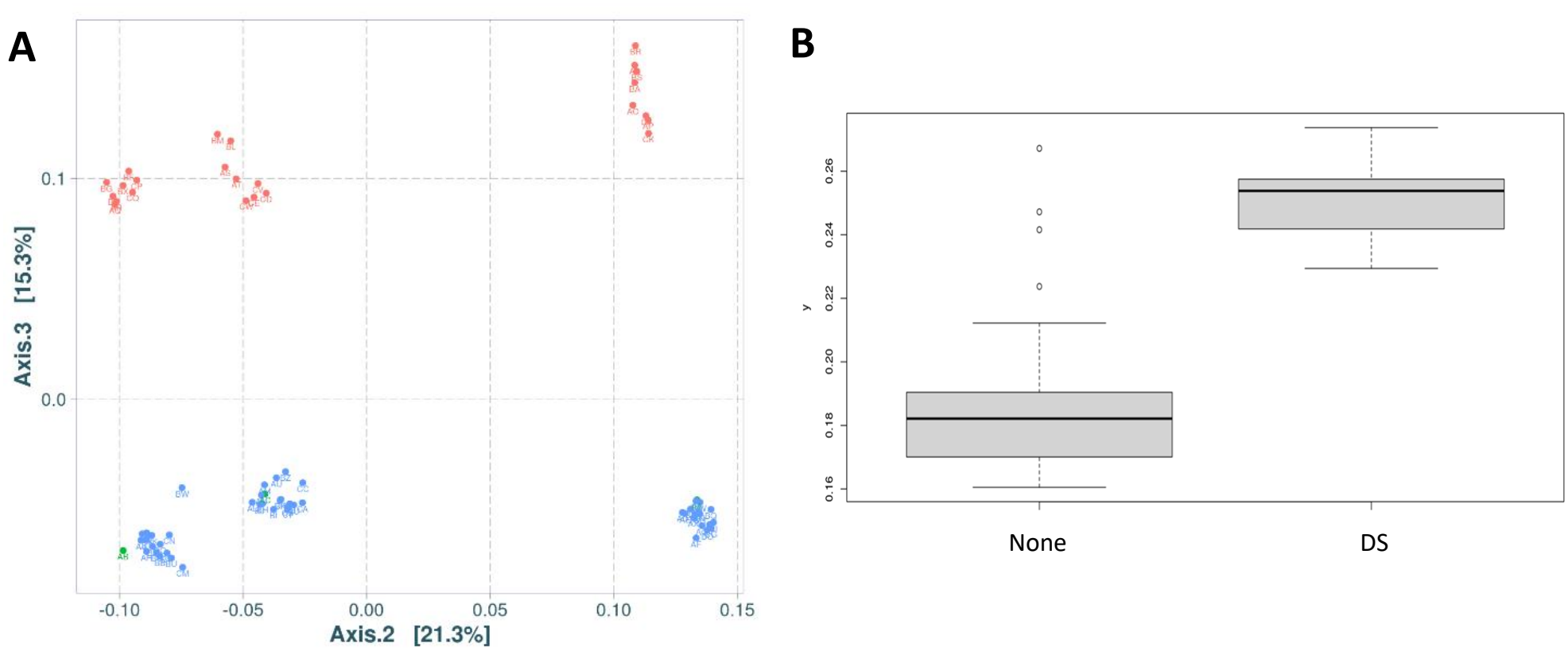
Impact of DS protectant on the Beta diversity analysis of the different cDNA samples. A. Beta diversity analysis via the Bray-Curtis distance (PCoA). With protectant (DS), red; No protectant, blue; Fresh samples, green. Samples are clustered by animal. B. Bray-Curtis distance of DS protected and un-protected samples to fresh ones.

Indeed, dissimilarity between fresh and treated samples was greater when the DS protectant was used (Figure 5B), indicating more profound alterations in bacterial community structure when upon addition of the chemical protectant.

Differential analysis focusing on the presence or absence of the DS protectant (Supplementary Table S5) revealed that, compared to fresh samples, nineteen ASVs were significantly depleted in the non-protected samples. However, ef_aldex values were ranging from -1.47 to -0.5 (except for an ASV related to MVP-15_species for which the ef value was -4.09), suggesting overall modest community differences. In DS-protected samples, 54 ASVs were depleted relative to fresh samples, with 33.3% of these exhibiting an ef value >2.0, reflecting more substantial community shifts. Consistent with the family-level observations (Figure 4), members of Prevotellaceae (i.e. Prevotellaceae_UCG-004 species and Prevotellaceae_YAB2003 group species) and Bacteroidales (Bacteroidales_UCG-001 species) were depleted in DS-trated samples, whereas ASVs belonging to Oscillospiraceae_species and *Ruminococcus* were enriched (Supplementary Table S5). To note, Atopobiaceae_species, Erysipelotrichaceae_UCG-009_species, Firmicutes_A_species, *Mogibacterium*_species and Oscillospiraceae_species ASVs were consistently depleted before storage in both DNA and cDNA analyses, suggesting that they may serve as markers of the preservation process and represent taxa particularly resistant to storage-induced stresses.

## Discussion

The present study was undertaken to evaluate how preservation conditions and the duration of sample storage affect rumen microbiota analysis results, and to identify the bacterial populations that are most sensitive to these storage parameters, using both DNA- and RNA-based approaches. In most published studies on microbiota composition and diversity, rumen contents from several animals are pooled before preservation and storage. However, individual animal variability -stemming from intrinsic differences in rumen microbiota (Gleason and White, 2018; Mizrahi and Jami, 2018)-must be taken into account. Accordingly, we analyzed rumen fluid from three donor cows separately, as our recent work demonstrated that preservation can maintain cow-specific microbial fingerprints (Tournayre et al., 2026).

### DNA-based *vs* RNA-based amplicon profiling yield different bacterial compositions

We performed parallel DNA- and cDNA-based profiling. RNA-based analysis (which reflects transcriptionally active microbes) provides a more functional view of the community. Although the major bacterial phyla and families were common to both datasets, the relative abundance of several key taxa differed. At the phylum level, Fibrobacterota was more abundant in cDNA libraries than in DNA libraries; at the family level, a similar pattern was observed for Ruminococcaceae. These taxa contain fibrolytic bacteria such as *Fibrobacter succinogenes* and *Ruminococcus flavefaciens*, which are among the most metabolically active rumen members despite their low overall abundance (Moraïs and Mizrahi, 2019). Thus, low-abundance taxa can nevertheless exert substantial functional influence in the rumen, as previously reported (Comtet Marre et al 2017). Comparable finding have been reported elsewhere. Johnson et al. showed that Firmicutes dominated the cDNA sequences of the rumen solid fraction (∼80% of the active population) whereas Bacteroidota dominated DNA sequences (Johnson et al, 2025). Fibrobacterota was also more abundant in the RNA-based communities than in DNA-based ones, in both solid and liquid fractions. Earlier work by Li et al observed similar taxonomic shifts between DNA- and cDNA-derived amplicon data (Li et al., 2016). Proteobacteria appeared the dominant phylum in the RNA-based dataset of Li et al., but subsequent metatranscriptomic studies reported only a few percent of total bacterial reads belonging to this phylum, suggesting a methodological bias (Comtet-Marre et al, 2017; Li et al, 2019; Firrincieli et al, 2024). Johnson et al. also reported a bloom of Proteobacteria sequences after 60 days of storage, suggesting that this phylum may be relatively resistant to degradation; we did not observe such an effect in our data. Discrepancies between DNA- and RNA-based microbiota profiling have been highlighted in a variety of ecosystems (Ceretto and Weinig, 2025; Dyroff et al., 2025; Li et al., 2017). They can arise from differences in the metabolic activity of the taxa: DNA-based profiling reflects 16S rRNA gene copy number whereas RNA-based profiling reflects the transcriptional state of each taxon. Also, DNA can persist after cell death, while rRNA is expected to represent living cells more faithfully -particularly relevant for our samples which were collected before the morning feeding from fasted animals. Under such conditions, taxa adherent to plant particles, such as *Fibrobacter*, can maintain metabolic activity (Neumann et al., 2018). Finally, differences in extraction ptotocols for DNA and RNA likely contribute to variations in nucleic acid recovery efficiency.

### Effect of storage time

DNA-based profiling revealed a specific depletion of ASVs with increasing storage time, detectable after just one month. Most of the depleted ASVs belonged to Gram-negative bacterial genera (*Fibrobacter, Prevotella, Succinivibrio, Anaerovibrio, Treponema, Ruminobacter, Victivallaceae_species*). This pattern corroborates previous reports, including our own (Tournayre et al., 2026). Gram-positive bacteria generally tolerate freezing and freeze-thaw cycles better than Gram-negative bacteria, likely because of their thicker peptidoglycan layer. In contrast, Gram-negative membranes are more vulnerable to ice-crystal formation during freezing, leading to DNA release and potential degradation upon thawing (Gao et al., 2007; Grecz et al., 1980; Miyamoto-Shinohara et al., 2008). Johnson et al. also documented a time-dependant decline of Gram-negative taxa, particularly evident in genera such as *Prevotella, Fibrobacter* and *Treponema*, in both solid and liquid rumen fractions (Johnson et al, 2025). Interestingly, our differential analysis identified several Gram-positive taxa (Atopobiaceae, Erysipelotrichaceae, *Mogibacterium*, Oscillospiraceae and Firmicutes_A_species) as depleted in fresh samples, suggesting that these bacteria were better preserved during storage and yielded more DNA/RNA, thereby artificially increasing their relative abundance after preservation (whether by prolonged storage or by adding the DS protectant). Recent work has shown that storage and DNA-extraction methods can differentially affect reads length and quality for Gram-negative versus Gram-positive bacteria (Amorin de Hegedus et al., 2026). Consistent with Johnson et al. (Johnson et al, 2025), our data indicated that the metabolically active (RNA-based) populations are more stable over time than DNA-based populations. Nevertheless, for both DNA and RNA-based analyses, we observed an increase in alpha diversity with storage time, especially pronounced for cDNA libraries. RNA is known to be labile; we hypothesize that progressive RNA degradation produces fragmented transcripts that are mistaken for distinct ASVs, thereby inflating observed diversity . The fact that evenness indices were unchanged suggests that degradation affected bacterial RNAs from dominant and rare taxa equally. Given the impact of storage time on both alpha and beta diversity, several authors have recommended limiting storage time to less then 30 days (Johnson et al., 2025; Liu et al., 2025). Our results support a similar guideline, regardless of whether DNA or RNA is the target for microbiota analysis.

### DNA/RNA Shield protectant modifies RNA-based bacterial profiles

Various preservation solutions have been proposed for microbial community or nucleic acid storage. Cryoprotectants such as glycerol, maltodextrin or trehalose have been tested on human and pig fecal microbiota, and were shown to alter taxonomic composition of the microbial community (Li et al., 2023). Penetrating cryoprotectants (glycerol, dimethyl sulfoxide) are often preferred, because they reduce intracellular ice formation (Hubálek, 2003). Fligerova et al. reported that ethanol or glycerol had little effect on rumen sample clustering, and identified PBS-glycerol and storage at -80 °C as optimal for preserving DNA-based rumen bacterial profiles (Fliegerova et al., 2014). However, later studies found that glycerol failed to prevent loss of certain taxa in gut ecosystems (Alessandri et al., 2024; Biclot et al., 2022). DMSO is frequently used for rumen samples destined for fermentation studies, although it can be toxic to the microbiota (Belanche et al., 2019; Njokweni et al., 2021). We have shown that DMSO combined with −80°C storage offers a good compromise for preserving fermentative activity while maintaining donor-specific DNA-based community structure (Tournayre et al., 2026).

For RNA preservation in metatranscriptomic studies, freezing at -80°C together with commercial stabilizers such as RNAlater has been common (Comtet-Marre et al., 2017; Grijalva-Hinojos et al., 2025; Li et al., 2017). In the present work, we evaluated the DNA/RNA Shield reagent (Zymo research), a product marketed for both DNA and RNA preservation, even at ambient temperatures. It has been recommended for human stool and oral cavity samples (Kazantseva et al., 2021; Klassert et al., 2025; Maghini et al., 2024), and recently added to rumen-pellet preparations for high molecular weight DNA extraction (Amorin de Hegedus et al., 2026), but not during the freezing and storage steps as we performed. Our results demonstrate that DNA/RNA Shield improves RNA preservation, with no biased increase of alpha diversity indexes. However, cDNA profiling revealed substancial shifts in taxonomic composition when the protectant was used: Prevotellaceae and Bacteroidales decreased whereas Oscillospiraceae and Ruminococcaceae increased, independent of temperatrure and storage duration. These taxa play key metabolic roles in the rumen: for instance, *Prevotella* species, major contributors to the Prevotellaceae family in our dataset, are involved in protein and hemicellulose processing and are known to produce propionate, a gluconeogenic substrate for the animal (Betancur-Murillo et al., 2022). Members of the Oscillospiraceae family are associated to the rumen epithelium where they may contribute to barrier functions, and are correlated to higher ruminal fermentation efficiency (Chen et al., 2024). Because the abundance of many ASVs was stastistically altered (54 depleted in DS-treated samples, 33% with ef>2), the protectant can bias the relative abundance of metabolically active taxa, and consequently lead to misinterpretation of data.

### Impact of other tested parameters

The preservation method influences rumen microbial compostion as assessed by 16S DNA amplicon sequencing (Budel et al., 2022; Granja-Salcedo et al., 2017; Liu et al., 2025). For example, Martinez-Fernandez et al. reported significant differences in relative abundances of Elusimicrobia, Fibrobacteres, Lentisphaerae, Spirochaetes, and Verrucomicrobia, between two processing methods (Martinez-Fernandez et al., 2019). In our study, storage temperature (–20 °C vs. –80 °C) did not significantly affect microbial diversity or community composition, consistent with most previous reports (Granja-Salcedo et al., 2017; Liu et al., 2025). Thawing temperature (4°C *vs* 39°C) also had no significant impact on alpha and beta diversity for DNA-based profiling. While thawing temperature is known to affect RNA integrity, DNA is relatively resistant to a single freeze-thaw cycle (Botling et al., 2009; Johnson et al., 2025). Pelletization prior to storage did not alter DNA-based community composition, but it did affect alpha diversity in cDNA-based analyses. Pelletization was previously reported to improve DNA yield and detection of fragile taxa (Granja-Salcedo et al., 2017; Martinez-Fernandez et al., 2019).

### Conclusion

Our study identified an optimal preservation strategy for fresh rumen fluid that minimizes the impact of storage on bacterial communitiy composition and activity as measured by 16S profiling. We recommend limiting storage to no more than one month to keep bacterial profiles as close as possible to those of fresh samples, irrespective of whether DNA or RNA is the target. Pelletization before freezing does not confer a clear advantage and is therefore not necessary. Although the DNA/RNA Shield reagent improves RNA integrity, it significantly modifies the alpha and beta diversity in cDNA-based sequencing, potentially biasing the relative abundance of key active taxa. Consequently, caution is needed when interpreting functional microbiota data obtained with this protectant. Overall, our findings underscore the importance of rigorous sample handling protocols for reliable bacterial profiling results. Future work should confirm these recommendations with a higher number of cows and explore additional preservation parameters of interest.

## Acknowledgements

The authors are grateful to Jeanne Danon and Alexandra Durand from MEDIS (INRAE), Yacine Lebbaoui and Laurie Guillot (Lallemand) for sample treatments and analyses. We also thank the personnel from the UE Herbipole for animal care and sampling at the experimental farm in Theix. This research was supported by the INRAE Animal Physiology and Livestock Systems and the Microbiology and Food Chain divisions. The authors also thank ADISSEO, CARGILL, CCPA-DELTAVIT, CMI-ROUILLER, LALLEMAND, MG2MIX, MIXSCIENCE and PHILEO-LESAFFRE for funding and helpful discussion.

## Data availability

All other relevant data have been integrated into the manuscript and in the supplementary files.

## Author contributions

LD, FCD and EF designed the experiment, and analysed the samples. PR carried out the bioinformatic analysis. PR, LD, FCD, and EF analysed and interpreted the data. LD, FCD and EF wrote the manuscript, and prepared the figures. All the authors reviewed, edited and approved the manuscript.

