## Supplementary Figures for "Preservation conditions of cow rumen fluid impact differently the diversity and taxonomic composition of the rumen bacteria when analyzed by rDNA or rRNA amplicon profiling"

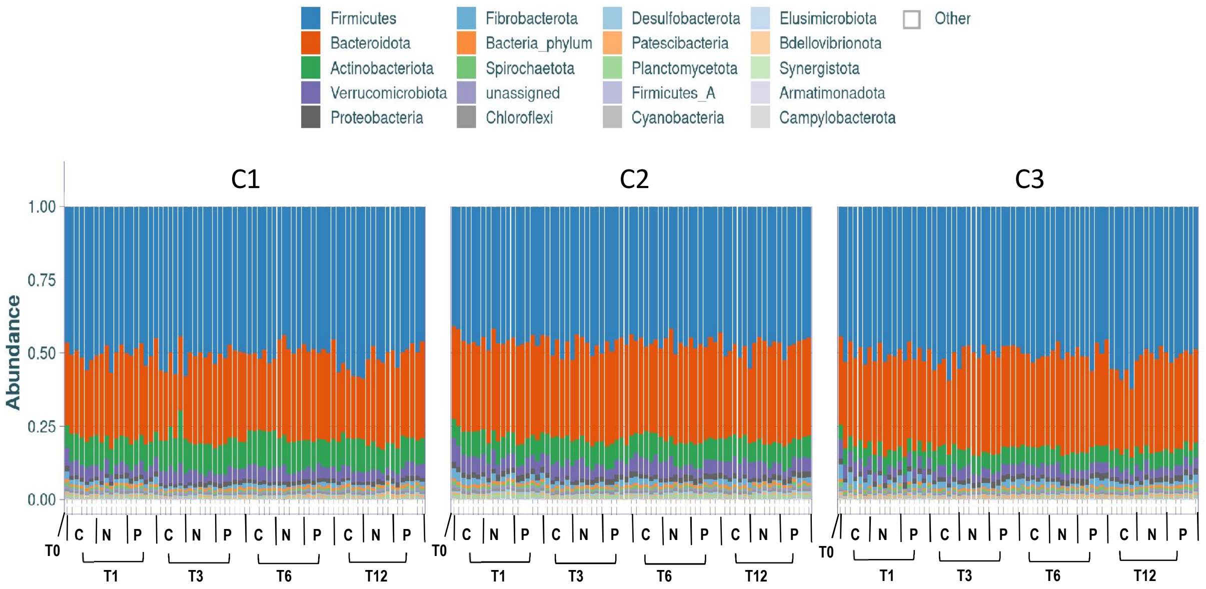


**Supplementary Figure S1. Bacterial phyla of the DNA samples from rumen fluid stored under various conditions**

The composition of the bacterial phyla is given for the 3 cows separately. T0: Fresh samples; T1, T3, T6, T12: samples after one, three, six- or twelve-months conservation. C: samples preserved with the protectant (DS); N: samples without DS protectant; P: pellets. For each of these conditions, the six samples are presented according to the following order: samples frozen at -20°C and thawed at 39°C, samples frozen at -20°C and thawed at 4°C, samples frozen at -80°C and thawed at 39°C, samples frozen at -80°C and thawed at 4°C, samples frozen in $_{liq}N_2$ and thawed at 39°C, samples frozen in $_{liq}N_2$ and thawed at 4°C.

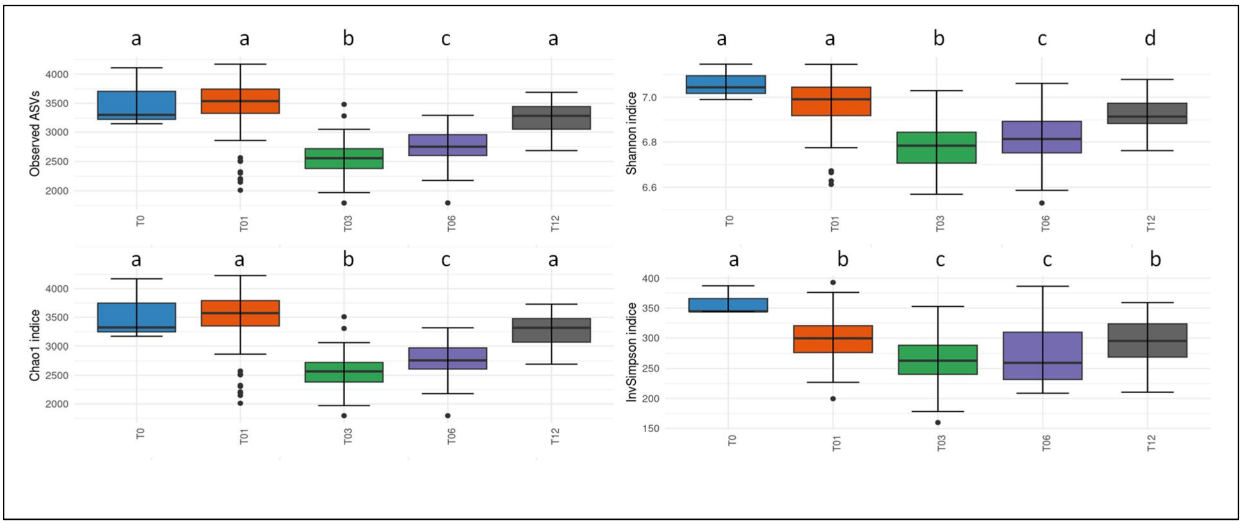


**Supplementary Figure S2**. **Impact of time on alpha diversity indices.**

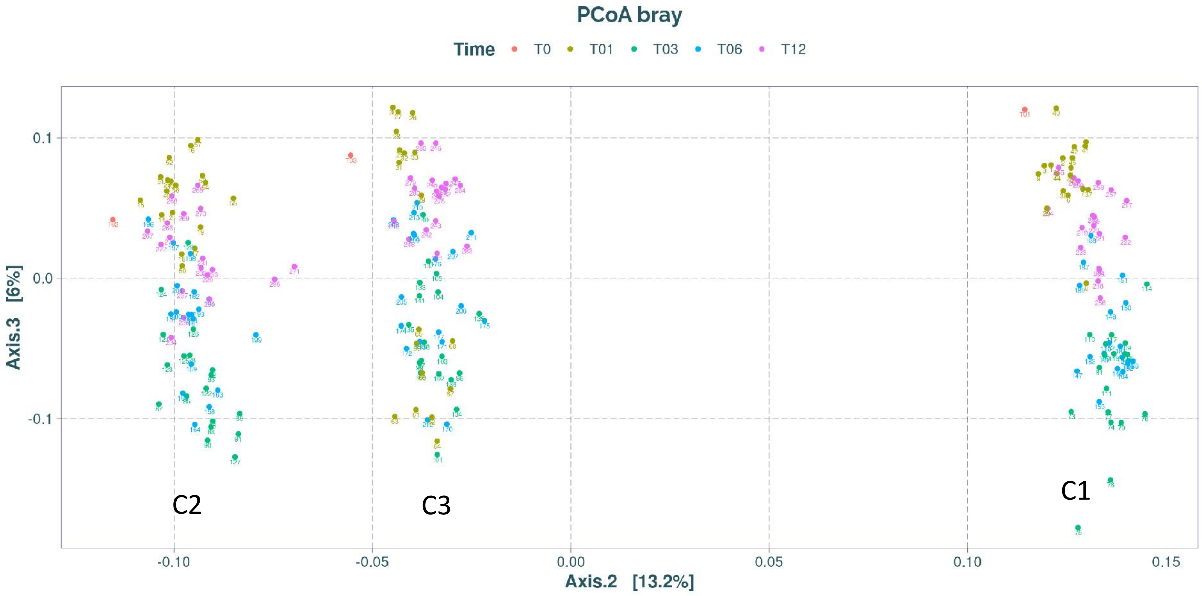


**Supplementary Figure S3**. **Comparison of bacterial community composition using principal coordinate analysis (PCoA) plots using Bray Curtis distances.** The samples are colored according to storage time: T0 (fresh), red; T1 (one month), khaki green; T3 (three months), green; T6 (six months), blue; T12 (twelve months), purple. The samples clustered by cow (C1, C2, C3).

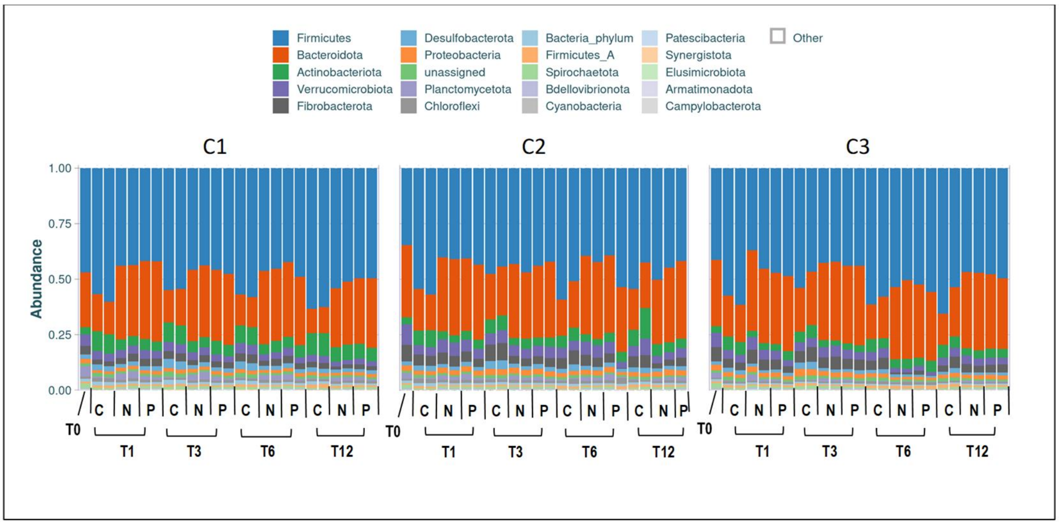


**Supplementary Figure S4. Bacterial phyla of the cDNA samples from rumen fluid stored under various conditions**

The composition of the bacterial phyla is given for the 3 cows separately. T0: Fresh samples; T1, T3, T6, T12: samples after one, three, six- or twelve-months conservation. C: samples preserved with cryoprotectant (DS); N: samples without cryoprotectant; P: pellets. For each of these conditions, the six samples are presented according to the following order: samples frozen at -80°C, samples frozen in $_{liq}N_2$.

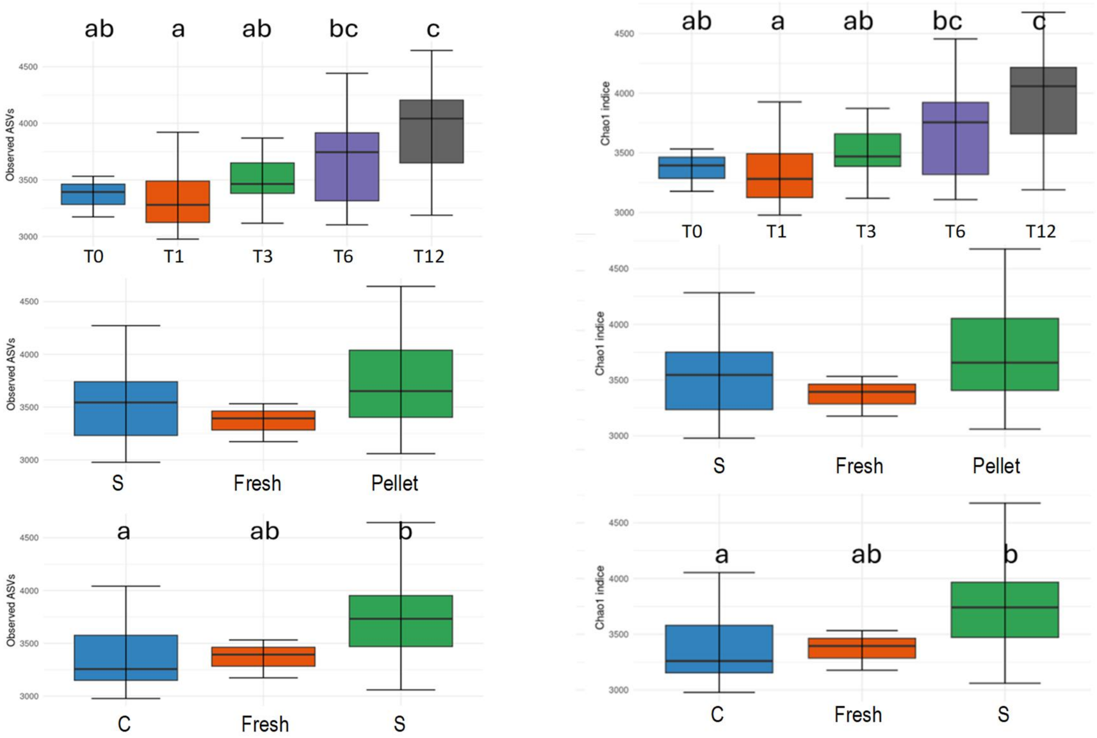


**Supplementary Figure S5. Box plots of alpha diversity indices (Observed ASV, left panels; Chao1, right panels) of the active bacterial community (cDNA) according to the storage condition.**
Top panels, effect of storage time; middle panels, effect of pelletization; bottom panels, effect of protectant DNA/RNA Shield (DS).
S, stored raw samples; fresh, fresh samples; pellet, samples stored as pellets; C, samples stored with DS protectant.
