## Supplementary Tables for "Preservation conditions of cow rumen fluid impact differently the diversity and taxonomic composition of the rumen bacteria when analyzed by rDNA or rRNA amplicon profiling"

**Supplementary Table S1.** Table of the best models containing the variables DS protectant (Protec), pelletization (Pellet), storage temperature (Temp), thawing temperature (Thaw) and time as fixed factors, ranked by AICc.

| Model | Int | Protec | Pellet | Temp | Thaw | Time | df | logLik | AICc | delta | weight |
|---|---|---|---|---|---|---|---|---|---|---|---|
| 17 | 0.3497 | | | | | + | 5 | 473.593 | -936.9 | 2.73 | 0.201 |
| 9 | 0.3552 | | | | + | | 4 | 468.963 | -929.7 | 9.89 | 0.006 |
| 3 | 0.3526 | | + | | | | 4 | 468.304 | -928.4 | 11.21 | 0.003 |
| 2 | 0.3514 | + | | | | | 4 | 468.253 | -928.3 | 11.31 | 0.003 |
| 25 | 0.3519 | | | | + | + | 6 | 469.787 | -927.2 | 12.45 | 0.002 |
| 19 | 0.3492 | | + | | | + | 6 | 468.993 | -925.6 | 14.04 | 0.001 |
| 18 | 0.3501 | + | | | | + | 6 | 468.937 | -925.5 | 14.15 | 0.001 |

Interactions between the variables were also tested but none of the models identified such interactions.

**Supplementary Table S2.** ALDEx2 differential analysis of time effect on relative bacterial abundances obtained by DNA-based amplicon profiling

| Marker taxa | depleted_group | targeted comparison | ef_aldex | padj |
|---|---|---|---|---|
| Firmicutes_A_species | T0 | T0-T01 | 1.71 | 0.0112 |
| Atopobiaceae_species | T0 | T0-T03 | 0.92 | 0.0216 |
| UBA9715_species | T0 | T0-T03 | 0.80 | 0.0450 |
| F082_species | T0 | T0-T03 | 1.90 | 0.0046 |
| Sodaliphilus_species | T0 | T0-T03 | 0.03 | 0.0156 |
| Firmicutes_A_species | T0 | T0-T03 | 2.19 | 0.0110 |
| Listeria_species | T0 | T0-T03 | 1.91 | 0.0342 |
| Christensenellaceae_R-7_group_species | T0 | T0-T03 | 1.04 | 0.0256 |
| Lachnoclostridium_B_species | T0 | T0-T03 | 1.69 | 0.0435 |
| Syntrophococcus_species | T0 | T0-T03 | 1.90 | 0.0447 |
| Oscillospiraceae_species | T0 | T0-T03 | 1.51 | 0.0211 |
| Mogibacterium_species | T0 | T0-T03 | 1.03 | 0.0448 |
| Stenotrophomonas_species | T0 | T0-T03 | 1.15 | 0.0147 |
| F082_species | T0 | T0-T06 | 1.29 | 0.0159 |
| Firmicutes_A_species | T0 | T0-T06 | 1.94 | 0.0175 |
| Stenotrophomonas_species | T0 | T0-T06 | 0.86 | 0.0347 |
| Atopobiaceae_species | T0 | T0-T12 | 0.91 | 0.0259 |
| UBA9715_species | T0 | T0-T12 | 0.66 | 0.0401 |
| F082_species | T0 | T0-T12 | 1.05 | 0.0266 |
| Firmicutes_A_species | T0 | T0-T12 | 2.26 | 0.0082 |
| Anaerorhabdus_furcosa_group_species | T0 | T0-T12 | 1.02 | 0.0308 |
| Erysipelotrichaceae_UCG-008_species | T0 | T0-T12 | 1.44 | 0.0464 |
| Erysipelotrichaceae_UCG-009_species | T0 | T0-T12 | 0.98 | 0.0454 |
| Eubacterium_Q_species | T0 | T0-T12 | 0.01 | 0.0056 |
| Syntrophococcus_species | T0 | T0-T12 | 1.46 | 0.0346 |
| Mogibacterium_species | T0 | T0-T12 | 1.61 | 0.0155 |
| Stenotrophomonas_species | T0 | T0-T12 | 0.44 | 0.0401 |
| Bacteroidetes_BD2-2_species | T01 | T01-T0 | -1.26 | 0.0007 |
| 0319-6G20_species | T01 | T01-T0 | -0.85 | 0.0477 |
| Gastranaerophilales_species | T01 | T01-T0 | -1.52 | 0.0145 |

| | | | | |
|---|---|---|---|---|
| PB19_species | T01 | T01-T0 | -1.09 | 0.0003 |
| Fibrobacter_species | T01 | T01-T0 | -1.10 | 0.0239 |
| Acholeplasmatales_species | T01 | T01-T0 | -0.74 | 0.0002 |
| UBA3206_species | T01 | T01-T0 | -0.73 | 0.0028 |
| UCG-004_species | T01 | T01-T0 | -1.15 | 0.0115 |
| Bulleidia_species | T01 | T01-T0 | -0.23 | 0.0000 |
| Erysipelotrichales_species | T01 | T01-T0 | -0.46 | 0.0022 |
| Izemoplasmataceae_species | T01 | T01-T0 | -1.16 | 0.0002 |
| Lactobacillus_species | T01 | T01-T0 | -0.72 | 0.0152 |
| RUG14515_species | T01 | T01-T0 | -0.88 | 0.0008 |
| Clostridia_vadinBB60_group_species | T01 | T01-T0 | -1.43 | 0.0014 |
| Eubacterium_Q_species | T01 | T01-T0 | -0.22 | 0.0008 |
| possible_genus_Sk003-Sk004_species | T01 | T01-T0 | -0.23 | 0.0194 |
| Oscillibacter_species | T01 | T01-T0 | -0.83 | 0.0215 |
| Schwartzia_species | T01 | T01-T0 | -1.10 | 0.0052 |
| Pla4_lineage_species | T01 | T01-T0 | -1.66 | 0.0000 |
| p-1088-a5_gut_group_species | T01 | T01-T0 | -0.62 | 0.0012 |
| Paracaedibacteraceae_species | T01 | T01-T0 | -0.67 | 0.0186 |
| UBA1254_species | T01 | T01-T0 | -0.82 | 0.0012 |
| Rhodospirillales_species | T01 | T01-T0 | -2.09 | 0.0001 |
| Mitochondria_species | T01 | T01-T0 | -1.29 | 0.0018 |
| CACZYB01_species | T01 | T01-T0 | -0.88 | 0.0359 |
| M2PT2-76_termite_group_species | T01 | T01-T0 | -0.68 | 0.0029 |
| Treponema_ruminis | T01 | T01-T0 | -1.23 | 0.0007 |
| Treponema_species | T01 | T01-T0 | -1.45 | 0.0008 |
| WCHB1-41_species | T01 | T01-T0 | -1.31 | 0.0074 |
| horsej-a03_species | T01 | T01-T0 | -1.29 | 0.0326 |
| vadinBE97_species | T01 | T01-T0 | -1.79 | 0.0000 |
| Victivallaceae_species | T01 | T01-T0 | -1.38 | 0.0003 |
| DEV114_species | T01 | T01-T0 | -1.40 | 0.0032 |
| unassigned | T01 | T01-T0 | -0.99 | 0.0014 |
| Bacteroidales_UCG-001_species | T03 | T03-T0 | -1.04 | 0.0215 |
| Bacteroidetes_BD2-2_species | T03 | T03-T0 | -1.68 | 0.0005 |
| Prevotellaceae_UCG-003_species | T03 | T03-T0 | -0.52 | 0.0118 |
| U29-B03_species | T03 | T03-T0 | -0.83 | 0.0370 |
| 0319-6G20_species | T03 | T03-T0 | -0.93 | 0.0224 |
| Anaerolineaceae_species | T03 | T03-T0 | -0.86 | 0.0055 |
| Gastranaerophilales_species | T03 | T03-T0 | -2.85 | 0.0051 |
| PB19_species | T03 | T03-T0 | -2.26 | 0.0005 |
| Endomicrobium_species | T03 | T03-T0 | -1.61 | 0.0167 |
| Fibrobacter_species | T03 | T03-T0 | -1.26 | 0.0175 |
| Fibrobacter_succinogenes | T03 | T03-T0 | -0.37 | 0.0385 |
| Anaeroplasma_species | T03 | T03-T0 | -1.15 | 0.0407 |
| NED5E9_species | T03 | T03-T0 | -0.55 | 0.0452 |
| Acholeplasmatales_species | T03 | T03-T0 | -0.88 | 0.0000 |
| UBA3206_species | T03 | T03-T0 | -0.89 | 0.0017 |
| UCG-004_species | T03 | T03-T0 | -1.51 | 0.0093 |
| Bulleidia_species | T03 | T03-T0 | -0.53 | 0.0000 |

| | | | | |
|---|---|---|---|---|
| Erysipelotrichales_species | T03 | T03-T0 | -0.50 | 0.0005 |
| Izemoplasmataceae_species | T03 | T03-T0 | -1.19 | 0.0001 |
| Lactobacillus_species | T03 | T03-T0 | -0.93 | 0.0197 |
| Mycoplasma_species | T03 | T03-T0 | -0.96 | 0.0085 |
| RUG14515_species | T03 | T03-T0 | -1.64 | 0.0009 |
| CAG-1252_species | T03 | T03-T0 | -0.54 | 0.0026 |
| Clostridia_vadinBB60_group_species | T03 | T03-T0 | -1.95 | 0.0021 |
| Eubacterium_Q_species | T03 | T03-T0 | -0.77 | 0.0000 |
| possible_genus_Sk003-Sk004_species | T03 | T03-T0 | -0.12 | 0.0264 |
| Oscillibacter_species | T03 | T03-T0 | -0.90 | 0.0152 |
| W5053_species | T03 | T03-T0 | -0.86 | 0.0441 |
| Anaerovibrio_species | T03 | T03-T0 | -0.06 | 0.0296 |
| Schwartzia_species | T03 | T03-T0 | -0.37 | 0.0315 |
| Pla4_lineage_species | T03 | T03-T0 | -2.50 | 0.0000 |
| p-1088-a5_gut_group_species | T03 | T03-T0 | -2.19 | 0.0007 |
| Paracaedibacteraceae_species | T03 | T03-T0 | -0.93 | 0.0025 |
| CAG-239_species | T03 | T03-T0 | -1.48 | 0.0186 |
| UBA1254_species | T03 | T03-T0 | -0.90 | 0.0000 |
| Rhizobiaceae_species | T03 | T03-T0 | -0.51 | 0.0044 |
| Rhodospirillales_species | T03 | T03-T0 | -2.87 | 0.0000 |
| Mitochondria_species | T03 | T03-T0 | -1.00 | 0.0008 |
| CACZYB01_species | T03 | T03-T0 | -1.00 | 0.0367 |
| Ruminobacter_species | T03 | T03-T0 | -0.77 | 0.0189 |
| Succinivibrio_species | T03 | T03-T0 | -0.57 | 0.0298 |
| M2PT2-76_termite_group_species | T03 | T03-T0 | -1.20 | 0.0018 |
| Treponema_ruminis | T03 | T03-T0 | -1.62 | 0.0010 |
| Treponema_species | T03 | T03-T0 | -2.30 | 0.0005 |
| WCHB1-41_species | T03 | T03-T0 | -1.37 | 0.0175 |
| horsej-a03_species | T03 | T03-T0 | -1.24 | 0.0452 |
| Z20_species | T03 | T03-T0 | -1.60 | 0.0425 |
| vadinBE97_species | T03 | T03-T0 | -1.64 | 0.0001 |
| Victivallaceae_species | T03 | T03-T0 | -1.74 | 0.0000 |
| DEV114_species | T03 | T03-T0 | -1.80 | 0.0002 |
| unassigned | T03 | T03-T0 | -3.35 | 0.0015 |
| Bacteroidales_UCG-001_species | T06 | T06-T0 | -1.33 | 0.0208 |
| Bacteroidetes_BD2-2_species | T06 | T06-T0 | -1.49 | 0.0002 |
| 0319-6G20_species | T06 | T06-T0 | -0.90 | 0.0077 |
| Gastranaerophilales_species | T06 | T06-T0 | -2.40 | 0.0089 |
| PB19_species | T06 | T06-T0 | -1.50 | 0.0005 |
| Endomicrobium_species | T06 | T06-T0 | -1.56 | 0.0467 |
| Fibrobacter_species | T06 | T06-T0 | -1.53 | 0.0120 |
| Fibrobacter_succinogenes | T06 | T06-T0 | -0.43 | 0.0470 |
| Anaeroplasma_species | T06 | T06-T0 | -1.20 | 0.0302 |
| NED5E9_species | T06 | T06-T0 | -0.52 | 0.0258 |
| Acholeplasmatales_species | T06 | T06-T0 | -0.88 | 0.0000 |
| UBA3206_species | T06 | T06-T0 | -0.92 | 0.0008 |
| UCG-004_species | T06 | T06-T0 | -1.40 | 0.0058 |
| Bulleidia_species | T06 | T06-T0 | -0.51 | 0.0000 |

| | | | | |
|---|---|---|---|---|
| Erysipelotrichales_species | T06 | T06-T0 | -0.60 | 0.0003 |
| Izemoplasmataceae_species | T06 | T06-T0 | -1.29 | 0.0003 |
| Lactobacillus_species | T06 | T06-T0 | -0.94 | 0.0223 |
| Mycoplasma_species | T06 | T06-T0 | -0.70 | 0.0207 |
| RUG14515_species | T06 | T06-T0 | -1.07 | 0.0007 |
| CAG-1252_species | T06 | T06-T0 | -0.86 | 0.0044 |
| Clostridia_vadinBB60_group_species | T06 | T06-T0 | -1.95 | 0.0011 |
| Eubacterium_Q_species | T06 | T06-T0 | -0.84 | 0.0000 |
| possible_genus_Sk003-Sk004_species | T06 | T06-T0 | -0.61 | 0.0112 |
| Oscillibacter_species | T06 | T06-T0 | -1.06 | 0.0116 |
| W5053_species | T06 | T06-T0 | -0.77 | 0.0421 |
| Anaerovibrio_species | T06 | T06-T0 | -0.02 | 0.0378 |
| Pla4_lineage_species | T06 | T06-T0 | -2.17 | 0.0000 |
| p-1088-a5_gut_group_species | T06 | T06-T0 | -1.27 | 0.0029 |
| Paracaedibacteraceae_species | T06 | T06-T0 | -0.68 | 0.0177 |
| CAG-239_species | T06 | T06-T0 | -0.98 | 0.0293 |
| UBA1254_species | T06 | T06-T0 | -0.66 | 0.0002 |
| Rhizobiaceae_species | T06 | T06-T0 | -0.50 | 0.0085 |
| Rhodospirillales_species | T06 | T06-T0 | -1.98 | 0.0000 |
| Mitochondria_species | T06 | T06-T0 | -0.87 | 0.0009 |
| CACZYB01_species | T06 | T06-T0 | -1.12 | 0.0329 |
| Ruminobacter_species | T06 | T06-T0 | -0.66 | 0.0331 |
| Succinimonas_species | T06 | T06-T0 | -0.76 | 0.0436 |
| Succinivibrio_species | T06 | T06-T0 | -0.64 | 0.0396 |
| M2PT2-76_termite_group_species | T06 | T06-T0 | -0.95 | 0.0032 |
| Treponema_ruminis | T06 | T06-T0 | -1.28 | 0.0007 |
| Treponema_species | T06 | T06-T0 | -1.76 | 0.0005 |
| WCHB1-41_species | T06 | T06-T0 | -1.40 | 0.0090 |
| horsej-a03_species | T06 | T06-T0 | -1.56 | 0.0391 |
| vadinBE97_species | T06 | T06-T0 | -1.77 | 0.0000 |
| Victivallaceae_species | T06 | T06-T0 | -1.43 | 0.0000 |
| DEV114_species | T06 | T06-T0 | -1.31 | 0.0017 |
| unassigned | T06 | T06-T0 | -2.49 | 0.0018 |
| Bacteroidales_UCG-001_species | T12 | T12-T0 | -1.12 | 0.0149 |
| Bacteroidetes_BD2-2_species | T12 | T12-T0 | -1.36 | 0.0002 |
| 0319-6G20_species | T12 | T12-T0 | -1.01 | 0.0359 |
| Gastranaerophilales_species | T12 | T12-T0 | -1.81 | 0.0141 |
| PB19_species | T12 | T12-T0 | -1.39 | 0.0000 |
| Endomicrobium_species | T12 | T12-T0 | -1.43 | 0.0304 |
| Fibrobacter_species | T12 | T12-T0 | -1.67 | 0.0096 |
| Fibrobacter_succinogenes | T12 | T12-T0 | -0.51 | 0.0262 |
| Anaeroplasma_species | T12 | T12-T0 | -1.05 | 0.0437 |
| NED5E9_species | T12 | T12-T0 | -0.45 | 0.0426 |
| Acholeplasmatales_species | T12 | T12-T0 | -0.87 | 0.0000 |
| UBA3206_species | T12 | T12-T0 | -0.84 | 0.0009 |
| UCG-004_species | T12 | T12-T0 | -1.28 | 0.0012 |
| Bulleidia_species | T12 | T12-T0 | -0.22 | 0.0000 |
| Erysipelotrichales_species | T12 | T12-T0 | -0.44 | 0.0002 |

| | | | | |
|---|---|---|---|---|
| Izemoplasmataceae_species | T12 | T12-T0 | -1.18 | 0.0001 |
| Lactobacillus_species | T12 | T12-T0 | -0.52 | 0.0422 |
| RUG14515_species | T12 | T12-T0 | -0.67 | 0.0024 |
| Clostridia_vadinBB60_group_species | T12 | T12-T0 | -1.84 | 0.0014 |
| Oscillibacter_species | T12 | T12-T0 | -0.98 | 0.0105 |
| Schwartzia_species | T12 | T12-T0 | -0.55 | 0.0161 |
| Pla4_lineage_species | T12 | T12-T0 | -1.81 | 0.0000 |
| p-1088-a5_gut_group_species | T12 | T12-T0 | -0.37 | 0.0255 |
| Paracaedibacteraceae_species | T12 | T12-T0 | -0.47 | 0.0267 |
| CAG-239_species | T12 | T12-T0 | -0.93 | 0.0319 |
| UBA1254_species | T12 | T12-T0 | -0.62 | 0.0001 |
| Rhodospirillales_species | T12 | T12-T0 | -1.76 | 0.0000 |
| Mitochondria_species | T12 | T12-T0 | -1.18 | 0.0015 |
| CACZYB01_species | T12 | T12-T0 | -0.79 | 0.0409 |
| Ruminobacter_species | T12 | T12-T0 | -0.69 | 0.0346 |
| Succinimonas_species | T12 | T12-T0 | -1.10 | 0.0267 |
| Succinivibrio_species | T12 | T12-T0 | -0.67 | 0.0227 |
| MVP-15_species | T12 | T12-T0 | -1.33 | 0.0485 |
| M2PT2-76_termite_group_species | T12 | T12-T0 | -0.89 | 0.0005 |
| Treponema_ruminis | T12 | T12-T0 | -1.17 | 0.0009 |
| Treponema_species | T12 | T12-T0 | -1.82 | 0.0008 |
| WCHB1-41_species | T12 | T12-T0 | -1.58 | 0.0100 |
| horsej-a03_species | T12 | T12-T0 | -1.57 | 0.0247 |
| Z20_species | T12 | T12-T0 | -1.35 | 0.0350 |
| vadinBE97_species | T12 | T12-T0 | -2.07 | 0.0000 |
| Victivallaceae_species | T12 | T12-T0 | -1.24 | 0.0001 |
| DEV114_species | T12 | T12-T0 | -1.09 | 0.0009 |
| unassigned | T12 | T12-T0 | -1.21 | 0.0032 |

**Supplementary Table S3.** Impact of protectant DNA/RNA Shield (DS) on the relative abundance of selected bacterial families observed through cDNA amplicon profiling

| Family | Condition | T1 | T3 | T6 | T12 | Mean ratio |
|---|---|---|---|---|---|---|
| **Prevotellaceae** | **DS treated** | 38298 | 59789 | 48920 | 57566 | |
| | **others** | 73940 | 77568 | 104912 | 82049 | |
| | **ratio** | 0.52 | 0.77 | 0.47 | 0.70 | 0.61 |
| **Bacteroidales** | **DS treated** | 3091 | 5128 | 6006 | 4768 | |
| | **others** | 11801 | 11116 | 9898 | 11516 | |
| | **ratio** | 0.26 | 0.46 | 0.61 | 0.41 | 0.44 |
| **Ruminococcaceae** | **DS treated** | 50682 | 63039 | 78717 | 77291 | |
| | **others** | 31470 | 36385 | 45876 | 55424 | |
| | **ratio** | 1.61 | 1.73 | 1.72 | 1.39 | 1.61 |
| **Oscillospiraceae** | **DS treated** | 55893 | 79169 | 79590 | 104140 | |
| | **others** | 41636 | 45736 | 55788 | 71479 | |
| | **ratio** | 1.34 | 1.73 | 1.43 | 1.46 | 1.49 |

For each storage Time (T1 to T12), the values are the means of the relative abundance of the targeted family for the three cows and the targeted conditions.

The conditions are: DS treated, all samples treated with DS in combination with any other factor; others, all combination of factors without DS; Ratio: DS treated/others

**Supplementary Table S4.** Table of the best models containing the variables protectant (Protec). pelletization (Pellet). freezing temperature (Temp) and time as fixed factors and their interactions. ranked by AICc.

| Model | Protec | Pellet | Temp | Time | Protec:Pellet | df | logLik | AICc | delta | weight |
|---|---|---|---|---|---|---|---|---|---|---|
| 1 | + | | | | | 4 | 4171.44 | -334.27 | 0.00 | 0.96 |
| 1+2 | + | + | | | | 5 | 5168.53 | -336.14 | 8.13 | 0.02 |
| 1+2+5 | + | + | | | + | 5 | 5168.53 | -336.14 | 8.13 | 0.02 |

**Supplementary Table S5.** ALDEx2 differential analysis of DS protectant effect on relative bacterial abundances obtained by cDNA-based amplicon profiling

| Marker ASV | depleted_group | target comparison | ef_aldex | padj |
|---|---|---|---|---|
| Muribaculaceae_species | Fresh | Fresh-None | 1.77 | 0.0155 |
| Anaerolineaceae_species | Fresh | Fresh-None | 1.25 | 0.0478 |
| Eubacterium_ventriosum_group_species | Fresh | Fresh-None | 1.66 | 0.0152 |
| Lachnospiraceae_NK3A20_group_species | Fresh | Fresh-None | 1.32 | 0.0237 |
| Lachnospiraceae_UCG-008_species | Fresh | Fresh-None | 1.13 | 0.0413 |
| Oribacterium_species | Fresh | Fresh-None | 0.77 | 0.0266 |
| probable_genus_10_species | Fresh | Fresh-None | 0.75 | 0.0135 |
| Eubacterium_coprostanoligenes_group_species | Fresh | Fresh-None | 1.30 | 0.0262 |
| Eubacterium_nodatum_group_species | Fresh | Fresh-None | 1.84 | 0.0487 |
| Family_XIII_AD3011_group_species | Fresh | Fresh-None | 1.93 | 0.0215 |
| Mogibacterium_species | Fresh | Fresh-None | 1.38 | 0.0176 |
| Corynebacterium_species | Fresh | Fresh-DS | -2.56 | 0.0074 |
| Atopobiaceae_species | Fresh | Fresh-DS | -3.49 | 0.0116 |
| Atopobium_species | Fresh | Fresh-DS | -1.55 | 0.0265 |
| Olsenella_species | Fresh | Fresh-DS | -2.74 | 0.0024 |
| DNF00809_species | Fresh | Fresh-DS | -1.97 | 0.0020 |
| Coriobacteriia_species | Fresh | Fresh-DS | -3.76 | 0.0050 |
| Muribaculaceae_species | Fresh | Fresh-DS | -2.96 | 0.0029 |
| Prevotellaceae_NK3B31_group_species | Fresh | Fresh-DS | -1.45 | 0.0357 |
| Desulfovibrio_species | Fresh | Fresh-DS | -3.38 | 0.0002 |
| Mailhella_species | Fresh | Fresh-DS | -4.78 | 0.0031 |
| Firmicutes_A_species | Fresh | Fresh-DS | -2.12 | 0.0159 |
| Erysipelotrichaceae_UCG-009_species | Fresh | Fresh-DS | -1.30 | 0.0172 |
| Streptococcus_species | Fresh | Fresh-DS | -1.62 | 0.0119 |
| Christensenellaceae_R-7_group_species | Fresh | Fresh-DS | -2.87 | 0.0091 |
| Clostridia_species | Fresh | Fresh-DS | -2.35 | 0.0277 |
| Anaerofustis_species | Fresh | Fresh-DS | -1.33 | 0.0136 |
| Eubacterium_ruminantium_group_species | Fresh | Fresh-DS | -1.45 | 0.0018 |
| Eubacterium_ventriosum_group_species | Fresh | Fresh-DS | -2.09 | 0.0048 |
| Howardella_species | Fresh | Fresh-DS | -1.53 | 0.0419 |
| Lachnospiraceae_species | Fresh | Fresh-DS | -1.91 | 0.0403 |
| Lachnospiraceae_NK3A20_group_species | Fresh | Fresh-DS | -0.93 | 0.0283 |
| Lachnospiraceae_UCG-008_species | Fresh | Fresh-DS | -3.23 | 0.0030 |
| Marvinbryantia_species | Fresh | Fresh-DS | -2.61 | 0.0226 |
| Moryella_species | Fresh | Fresh-DS | -3.06 | 0.0173 |
| Oribacterium_species | Fresh | Fresh-DS | -3.37 | 0.0004 |

| | | | | |
| --- | --- | --- | --- | --- |
| Eubacterium_coprostanoligenes_group_species | Fresh | Fresh-DS | -3.37 | 0.0027 |
| Oscillospiraceae_species | Fresh | Fresh-DS | -3.12 | 0.0122 |
| Papillibacter_species | Fresh | Fresh-DS | -2.42 | 0.0308 |
| UCG-005_species | Fresh | Fresh-DS | -1.93 | 0.0488 |
| Oscillospirales_species | Fresh | Fresh-DS | -1.78 | 0.0130 |
| Ruminococcus_species | Fresh | Fresh-DS | -2.40 | 0.0048 |
| UCG-010_species | Fresh | Fresh-DS | -2.85 | 0.0027 |
| Peptococcaceae_species | Fresh | Fresh-DS | -2.34 | 0.0183 |
| Tyzzerella_species | Fresh | Fresh-DS | -1.94 | 0.0342 |
| RUG754_species | Fresh | Fresh-DS | -1.54 | 0.0480 |
| Succiniclasticum_species | Fresh | Fresh-DS | -6.02 | 0.0003 |
| Anaerovibrio_species | Fresh | Fresh-DS | -2.34 | 0.0214 |
| Selenomonas_A_species | Fresh | Fresh-DS | -2.49 | 0.0207 |
| Selenomonas_ruminantium | Fresh | Fresh-DS | -2.49 | 0.0002 |
| Selenomonas_species | Fresh | Fresh-DS | -3.02 | 0.0093 |
| Veillonellaceae_UCG-001_species | Fresh | Fresh-DS | -3.63 | 0.0114 |
| p-1088-a5_gut_group_species | Fresh | Fresh-DS | -1.50 | 0.0433 |
| Devosia_species | Fresh | Fresh-DS | -1.18 | 0.0284 |
| Alysiella_species | Fresh | Fresh-DS | -1.93 | 0.0170 |
| Pyramidobacter_species | Fresh | Fresh-DS | -0.54 | 0.0283 |
| unassigned | Fresh | Fresh-DS | -1.67 | 0.0043 |
| Gastranaerophilales_species | None | None-Fresh | -1.20 | 0.0399 |
| Endomicrobium_species | None | None-Fresh | -0.79 | 0.0337 |
| Anaeroplasma_varium | None | None-Fresh | -1.11 | 0.0000 |
| UBA3206_species | None | None-Fresh | -1.01 | 0.0023 |
| Mycoplasma_species | None | None-Fresh | -1.06 | 0.0027 |
| UBA3207_species | None | None-Fresh | -0.51 | 0.0040 |
| Clostridium_sensu_stricto_1_species | None | None-Fresh | -1.07 | 0.0126 |
| Tuzzerella_species | None | None-Fresh | -0.58 | 0.0028 |
| Pla4_lineage_species | None | None-Fresh | -0.87 | 0.0269 |
| Alphaproteobacteria_species | None | None-Fresh | -0.83 | 0.0052 |
| CAG-239_species | None | None-Fresh | -1.13 | 0.0006 |
| UBA1254_species | None | None-Fresh | -0.68 | 0.0113 |
| Rhodospirillales_species | None | None-Fresh | -1.47 | 0.0067 |
| MVP-15_species | None | None-Fresh | -4.09 | 0.0000 |
| Sediminispirochaeta_species | None | None-Fresh | -0.57 | 0.0303 |
| Treponema_species | None | None-Fresh | -0.69 | 0.0231 |
| Pyramidobacter_species | None | None-Fresh | -1.10 | 0.0330 |
| Z20_species | None | None-Fresh | -1.25 | 0.0005 |
| vadinBE97_species | None | None-Fresh | -1.15 | 0.0327 |
| Bacteroidales_UCG-001_species | DS | DS-Fresh | 1.37 | 0.0135 |
| Marinifilaceae_species | DS | DS-Fresh | 0.76 | 0.0093 |
| Bact-19_species | DS | DS-Fresh | 1.69 | 0.0439 |
| P3_species | DS | DS-Fresh | 0.84 | 0.0383 |
| Prevotellaceae_UCG-004_species | DS | DS-Fresh | 2.10 | 0.0199 |
| Prevotellaceae_YAB2003_group_species | DS | DS-Fresh | 1.10 | 0.0267 |
| Rikenellaceae_species | DS | DS-Fresh | 2.51 | 0.0010 |
| Rikenellaceae_RC9_gut_group_species | DS | DS-Fresh | 2.61 | 0.0071 |

| | | | | |
| --- | --- | --- | --- | --- |
| U29-B03_species | DS | DS-Fresh | 2.62 | 0.0029 |
| Bact-11_species | DS | DS-Fresh | 2.22 | 0.0279 |
| RC9_species | DS | DS-Fresh | 0.84 | 0.0247 |
| Bacteroidia_species | DS | DS-Fresh | 1.29 | 0.0380 |
| Gastranaerophilales_species | DS | DS-Fresh | 4.02 | 0.0024 |
| Vampirivibrionia_species | DS | DS-Fresh | 0.50 | 0.0356 |
| PB19_species | DS | DS-Fresh | 4.86 | 0.0000 |
| Endomicrobium_species | DS | DS-Fresh | 2.17 | 0.0009 |
| Anaeroplasma_species | DS | DS-Fresh | 3.12 | 0.0010 |
| Anaeroplasma_varium | DS | DS-Fresh | 1.55 | 0.0000 |
| UBA3206_species | DS | DS-Fresh | 2.00 | 0.0003 |
| UCG-004_species | DS | DS-Fresh | 3.32 | 0.0019 |
| Erysipelotrichales_species | DS | DS-Fresh | 1.23 | 0.0005 |
| Izemoplasmataceae_species | DS | DS-Fresh | 1.98 | 0.0010 |
| Izemoplasmatales_species | DS | DS-Fresh | 1.65 | 0.0038 |
| Mycoplasma_species | DS | DS-Fresh | 1.29 | 0.0004 |
| RF39_species | DS | DS-Fresh | 1.17 | 0.0076 |
| UBA660_species | DS | DS-Fresh | 0.65 | 0.0021 |
| UBA3207_species | DS | DS-Fresh | 1.90 | 0.0000 |
| UBA733_species | DS | DS-Fresh | 1.38 | 0.0030 |
| Clostridia_vadinBB60_group_species | DS | DS-Fresh | 2.78 | 0.0125 |
| Clostridium_sensu_stricto_1_species | DS | DS-Fresh | 1.60 | 0.0000 |
| Eubacterium_oxidoreducens_group_species | DS | DS-Fresh | 0.53 | 0.0298 |
| Eubacterium_xylanophilum_group_species | DS | DS-Fresh | 1.28 | 0.0021 |
| Lachnobacterium_species | DS | DS-Fresh | 0.90 | 0.0063 |
| Lachnoclostridium_species | DS | DS-Fresh | 1.33 | 0.0102 |
| Lachnospiraceae_NC2004_group_species | DS | DS-Fresh | 0.51 | 0.0077 |
| Pseudobutyrivibrio_species | DS | DS-Fresh | 0.66 | 0.0451 |
| Tuzzerella_species | DS | DS-Fresh | 1.19 | 0.0002 |
| UBA1258_species | DS | DS-Fresh | 1.06 | 0.0074 |
| XBB1006_species | DS | DS-Fresh | 0.41 | 0.0119 |
| Eubacterium_saphenum_group_species | DS | DS-Fresh | 0.15 | 0.0463 |
| Absconditabacteriales_(SR1)_species | DS | DS-Fresh | 2.90 | 0.0102 |
| Pla4_lineage_species | DS | DS-Fresh | 4.12 | 0.0032 |
| Alphaproteobacteria_species | DS | DS-Fresh | 1.58 | 0.0007 |
| CAG-239_species | DS | DS-Fresh | 2.08 | 0.0002 |
| UBA1254_species | DS | DS-Fresh | 1.46 | 0.0006 |
| Rhodospirillales_species | DS | DS-Fresh | 3.23 | 0.0036 |
| Mitochondria_species | DS | DS-Fresh | 1.07 | 0.0074 |
| RUG11420_species | DS | DS-Fresh | 1.08 | 0.0469 |
| Stenotrophomonas_species | DS | DS-Fresh | 1.95 | 0.0043 |
| MVP-15_species | DS | DS-Fresh | 3.70 | 0.0000 |
| Z20_species | DS | DS-Fresh | 1.46 | 0.0010 |
| vadinBE97_species | DS | DS-Fresh | 2.87 | 0.0047 |
| Victivallaceae_species | DS | DS-Fresh | 1.56 | 0.0249 |
| DEV114_species | DS | DS-Fresh | 1.81 | 0.0310 |
